# Cooperative functioning of voltage-gated sodium channels in lipid rafts and its role in epileptogenesis

**DOI:** 10.64898/2026.11.30.770193

**Authors:** Jose L. Hernández-Cáceres, Lidice Galan-Garcia, Jorge Iglesias-Fuster, Olga S. Ostroumova, Yury D. Nechipurenko

**Affiliations:** Cuban Center for Neurosciences, 15202 Avenida 25, Playa, La Habana 11600, Cuba; Institute of Cytology of Russian Academy of Science, Tikhoretsky ave. 4, 194064 St.°Petersburg, Russia; Engelhardt Institute of Molecular Biology, Russian Academy of Sciences, Vavilova Str. 32, 119991 Moscow, Russia

## Abstract

**Background/Objective:** Classical Hodgkin–Huxley (HH) models assume that voltage-gated sodium channels gate independently, predicting a smooth exponential rise in the action potential upstroke. Mammalian cortical pyramidal neurons, however, exhibit a sharp, kink-like onset that HH framework cannot reproduce. Cooperative gating—in which opening of one channel raises the opening probability of its neighbors—has been proposed as a possible explanation, but direct experimental observation of channel–channel interactions is not feasible at the moment. Accordingly, stochastic model of sodium channel cooperativity was developed. The model relies on a channel-to-channel micro-saltatory mechanism and use it to quantify the thermodynamic magnitude of cooperative bias as a function the number of interacting channels. The continuous Hodgkin–Huxley equations for sodium channel activation were mapped onto a 9-state discrete Markov chain (three closed, one open, four inactivated states). Cooperativity is implemented as an effective-voltage shift *V*_eff,*i*_ = *V*_appl_ + *J* ⋅ *n*_open,*i*_, where *J*is the coupling strength and *n*_open,*i*_ is the number of open neighbors in a linear chain.if J is positive, neighboring channel becomes closer to the open state. The simulated system is evolved with the exact Gillespie stochastic simulation algorithm for cluster sizes *N* = 2 to 691 at *J* = 4.0mV. The shift in half-activation voltage is converted to an apparent free-energy change, Δ*G* = *zF*Δ*V*_1/2_.

**Results:** In the absence of cooperativity, *V*_1/2_remains stable at 18–19 mV across all cluster sizes. Cooperative coupling produces a hyperpolarizing shift that increases monotonously with cluster size: 0.28 mV at *N* = 2, 2.0 mV at *N* = 9, 27 mV at *N* = 100, and 56 mV at *N* = 200. The corresponding free-energy bias rises from below thermal energy (Δ*G* ≈ 0.06 *kT* at *N* = 2) to several-fold above it (Δ*G* ≈ 12.6 *kT* at *N* = 200).

**Conclusion:** Cooperative at cluster sizes consistent with physical lipid rafts (*N* ≤ 200), it becomes thermodynamically dominant. The model accommodates both positive and negative cooperativity and generates testable predictions for activation-curve shifts, axon initial segment plasticity, and epileptogenesis.

## 1. Introduction

The Hodgkin–Huxley (HH) model remains the foundational description of action potential generation . Its central assumption is that both activation/inactivation particles as well as complete voltage-gated ion channels activate statistically independently: the opening of one channel carries no information about the state of its neighbors, and the macroscopic current is simply the sum of many independent microscopic events [Hodgkin & Huxley, 1952]. This assumption predicts a smooth, exponential rise in the action potential upstroke, as originally described for squid axons. Yet mammalian cortical pyramidal neurons exhibit a characteristically sharp, kink-like onset that HH kinetics cannot reproduce, even with extensive parameter adjustment [Nikitin et al., 2016]. The discrepancy is not a mere waveform detail: fast onset dynamics are directly linked to high-frequency encoding, precise spike timing, and sensitivity to rapidly changing synaptic inputs [Nikitin et al., 2017; Ilin et al., 2013]. Implications to pathology propensity, though insufficiently discussed, may also arise.

One mechanistic explanation for this kink might be cooperative gating: the opening of one channel increases the probability that neighboring channels open, beyond what membrane voltage alone predicts. This produces an avalanche-like onset far steeper than independent gating can generate [Nikitin et al., 2016; Huang et al., 2012]. Cooperativity is not confined to sodium channels. A broad range of channel classes—voltage-gated Ca^2+^ channels (Ca_v1.2/1.3), Na^+^ channels (Na_v1.5), potassium channels, TRP channels, HCN channels, ryanodine receptors, and IP_3_ receptors—have been reported to open and close in a coordinated manner, with functional implications ranging from excitation–contraction coupling to cardiac pacemaker and neuronal excitability [Dixon et al., 2022]. Axonal ion channels form localized clusters and behave cooperatively, confirming that channel–channel interactions are a measurable phenomenon shaping excitability [Kumar et al., 2024]. Conceiving the epilepsy-hallmark as an aberrant pacemaker potential [Altrup et al, 2003, Hernandez-Caceres and Brenes, 2026], the appearance of initial-phase kink-like the experimentally observed rise in the transformation from a pacemaker potential to paroxysmal depolarization shift could also involve cooperativity between ionic channels see Figure 1.

**Figure 1.**
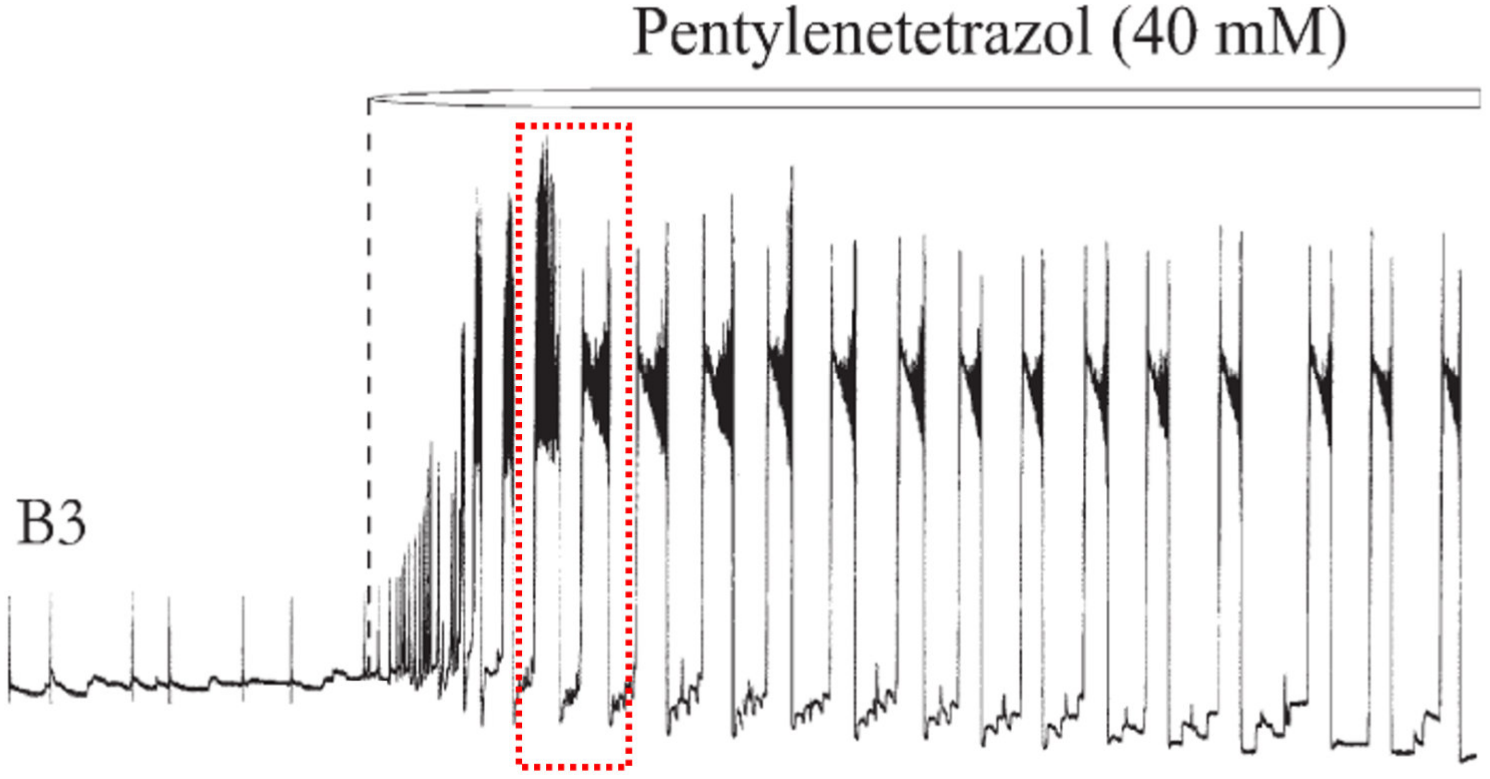
Emergence of rising-phase kink-like behavior during the transformation of a pacemaker potential to a paroxysmal depolarization shift (PDS) during the initial phase of 40 mM pentyleletetrazol application to Helix neuron B3. Authors’ unpublished data.

In spite of indirect evidences, experimental confirmation of cooperative gating remains elusive. Thus, a 2023 automated analysis of single-channel recordings concluded that wild-type Na_v1.5 channels show no reliable cooperative gating [Selimi et al., 2023]. A 2024 study using Hidden Markov models combined with binomial distribution analysis, however, found evidence of cooperative gating in large Na_v1.5 clusters [Tarasov et al., 2026]. The controversy is not new: as early as 1985, Kiss and Nagy reported that the binomial distribution expected for non-interacting channels failed to predict the observed numbers of open sodium channels, suggesting that adjacent channels may interact [Kiss & Nagy, 1985]. Evidence for negative cooperativity—where opening of one channel reduces the opening probability of its neighbors—has also been reported [Neumcke & Stämpfli, 1983].

The persistence of this controversy seems to arise from the fact that current techniques fail to directly observe the nature of channel–channel interactions in situ. Single-channel recordings provide indirect statistical inference, not direct visualization of coupling. This gap motivates the use of biophysically sound models, which can formalize specific coupling mechanisms and generate predictions that distinguish between competing interpretations [Choi, 2014].

### 1.1 Three levels of saltatory conduction

A useful framework for modeling inter-channel coupling comes from the concept of saltatory conduction, which operates at three mechanistically distinct levels. **Level 1** is classical node-to-node conduction in myelinated axons, driven by myelin geometry [Khodorov, 1974]. **Level 2** is micro-saltatory conduction between channel clusters: in thin unmyelinated C-fibers, Na_v1.8 channels cluster on lipid rafts, and action potentials propagate in a jumping manner from one raft to the next [Neishabouri & Faisal, 2014]. This is a mesoscopic organizational phenomenon—the jump occurs because one cluster depolarizes the membrane sufficiently to trigger the next, not because channels within a cluster interact allosterically. There are some experimental facts indicating that micro-saltatory conduction is a mode of propagation, not an optimization [Neishabouri & Faisal, 2014]. This can be relevant to the possibility that certain pathological states, as hyper-synchronization in epilepsy, arise from uncontrolled micro-saltatory manifestations: If micro-saltatory conduction lacks a regulatory mechanism for “termination or limiting,” abnormal excitation within a single axon under pathological conditions (such as Nav1.8 gain-of-function mutations) may intensify; whether this local axonal hyperexcitability can in turn drive paroxysmal depolarizations or even network-level seizures requires specific experimental evidence. **Level 3** is stochastic micro-saltatory conduction between individual channels: in stochastic simulations of thin axons, the action potential leaps ahead toward spontaneously formed clusters of open sodium channels, arising from the stochastic opening of individual channels rather than pre-existing structural organization [Faisal & Laughlin, 2007].

We propose a fourth level: purely electrical micro-saltatory coupling between individual channels in regions of exceptionally high channel density, such as the axon initial segment (AIS). In such regions, the spatial proximity of channels may permit a hybrid regime in which the boundary between stochastic channel-to-channel jumping and deterministic cluster-to-cluster propagation blurs. When combined with cooperative gating, this could create conditions favoring ectopic pacemaking and contribute to epileptogenesis. This hypothesis is consistent with the known plasticity of AIS sodium channels in epilepsy: after lithium-pilocarpine-induced status epilepticus, Na_v1.6 protein and mRNA expression at the hippocampal CA3 AIS increases within 24 hours and persists for 60 days, and the authors conclude that Na_v1.6 and ankyrin G may participate in AIS plasticity and play a role in epileptogenesis by regulating neuronal excitability [Feng et al., 2013]. More generally, such a mechanism can operate at the level of soma and force the pacemaker potential generating machinery towards the development of PDS. However, no study has directly tested whether micro-saltatory coupling between individual channels creates ectopic pacemaking foci, or whether exaggerated cooperativity interacts with this mechanism to promote epileptogenesis.

### 1.2 Scope and structure of this paper

We distinguish two tiers of argument. **Tier 1 (established):** micro-saltatory conduction exists in thin axons with clustered channels and does not confer metabolic or velocity advantages [Neishabouri & Faisal, 2014]; AIS channel composition is plastic in epilepsy models [Feng et al., 2013]; and cooperative gating of sodium channels enhances action potential onset rapidness and high-frequency encoding [Huang et al., 2012; Ilin et al., 2013]. **Tier 2 (hypothesis):** in regions of exceptionally high channel density such as the AISas well as areas of the nerve cell membrane rich in lipid rafts, spatial proximity of individual channels could permit a micro-saltatory-like mode of electrical coupling; combined with exaggerated cooperative gating, this could favor aberrant pacemaking and contribute to epileptogenesis. This tier has not been directly tested, and envisaging its plausibility is worth.

To formalize this hypothesis, we develop a stochastic model that maps the continuous HH equations onto a discrete-state Markov chain and implements cooperative coupling through an effective voltage sensed by each channel. The model accommodates both positive cooperativity (opening of a neighbor raises opening probability) and negative cooperativity (opening of a neighbor lowers it), and we use it to quantify the thermodynamic magnitude of cooperative bias as a function of cluster size. We then discuss the implications for pacemaking, PDS, and epileptogenesis.

## 2. Methods

### 2.1 Classical Hodgkin–Huxley sodium channel kinetics

The model is built on the classical Hodgkin–Huxley (HH) description of the voltage-gated sodium channel [Hodgkin & Huxley, 1952]. In this description, the channel is composed of three independent activation (m) gates and one independent inactivation (h) gate. The probability that a channel is open is *m*^3^*h*, and the gating variables evolve according to

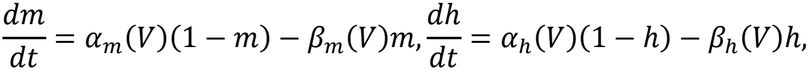

where *V*is the membrane potential and the rate constants *α*_*m*_(*V*), *β*_*m*_(*V*), *α*_*h*_(*V*), and *β*_*h*_(*V*)have dimensions of [time]^−1^. The voltage-dependent rate constants are those of the original HH model:

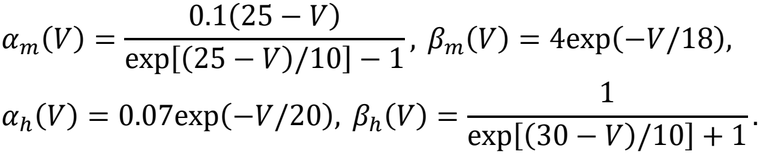

All simulations use the rate constants at 6.3 °C, as in the original HH formulation.

### 2.2 Discrete-state Markov representation

For stochastic simulation of a finite cluster of channels, the continuous HH equations are mapped onto an equivalent discrete-state Markov chain. Each channel occupies one of nine states: three closed states *C*_0_, *C*_1_, *C*_2_, *C*_3_, one open state *O*, and four inactivated states *I*_0_, *I*_1_, *I*_2_, *I*_3_. The transitions and corresponding voltage-dependent propensities are presented in Table 1.

**Table 1.**
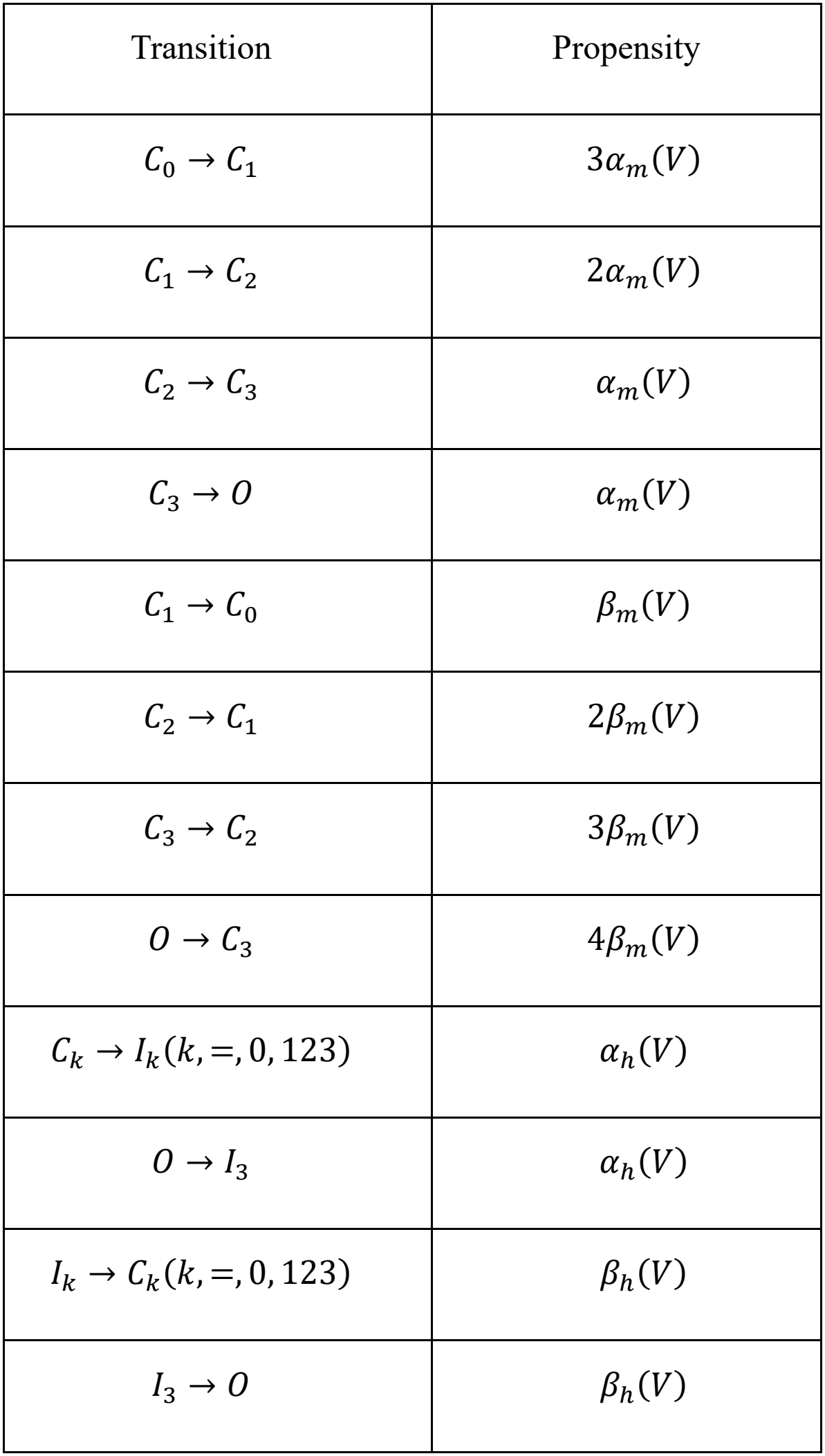
propensity functions associated to channel states derived from the HH model for squid axon sodium channels.

| Transition | Propensity |
|---|---|
| *C*<sub>0</sub> → *C*<sub>1</sub> | 3*α*<sub>*m*</sub>(*V*) |
| *C*<sub>1</sub> → *C*<sub>2</sub> | 2*α*<sub>*m*</sub>(*V*) |
| *C*<sub>2</sub> → *C*<sub>3</sub> | *α*<sub>*m*</sub>(*V*) |
| *C*<sub>3</sub> → *O* | *α*<sub>*m*</sub>(*V*) |
| *C*<sub>1</sub> → *C*<sub>0</sub> | *β*<sub>*m*</sub>(*V*) |
| *C*<sub>2</sub> → *C*<sub>1</sub> | 2*β*<sub>*m*</sub>(*V*) |
| *C*<sub>3</sub> → *C*<sub>2</sub> | 3*β*<sub>*m*</sub>(*V*) |
| *O* → *C*<sub>3</sub> | 4*β*<sub>*m*</sub>(*V*) |
| *C*<sub>*k*</sub> → *I*<sub>*k*</sub>(*k*, =, 0, 123) | *α*<sub>*h*</sub>(*V*) |
| *O* → *I*<sub>3</sub> | *α*<sub>*h*</sub>(*V*) |
| *I*<sub>*k*</sub> → *C*<sub>*k*</sub>(*k*, =, 0, 123) | *β*<sub>*h*</sub>(*V*) |
| *I*<sub>3</sub> → *O* | *β*<sub>*h*</sub>(*V*) |

**Table 2.** Cooperative shift in half-activation voltage and apparent free-energy change as a function of cluster size. *(Calculations based on V_1/2_ extracted from normalized activation curves at J = 0 and J = 4.0mV).*

| Cluster size *N* | *V*<sub>1/2</sub>at *J* = 0(mV) | *V*<sub>1/2</sub>at *J* = 4(mV) | Δ*V*<sub>1/2</sub>(mV) | Δ*G*(kJ/mol) | Δ*G*(*kT*) |
|---|---|---|---|---|---|
| 2 | 18.44 | 18.16 | 0.28 | 0.16 | ≈ 0.06 |
| 5 | 18.25 | 17.35 | 0.90 | 0.52 | ≈ 0.20 |
| 9 | 18.30 | 16.30 | 2.00 | 1.16 | ≈ 0.45 |
| 20 | 18.40 | 12.90 | 5.50 | 3.18 | ≈ 1.23 |
| 100 | 18.00 | -9.00 | 27.00 | 15.63 | ≈ 6.06 |
| 146 | 18.00 | -23.00 | 41.00 | 23.73 | ≈ 9.20 |
| 200 | 19.00 | -37.00 | 56.00 | 32.42 | ≈ 12.56 |
| *691* | *20.00* | *-85.00* | *105.0* | *60.78* | ≈ *23.56* |

The integer pre-factors (3, 2, 1 for forward m-transitions; 1, 2, 3, 4 for backward m-transitions) correspond to the combinatorics of independent gating subunits. To illustrate, a simple version of a HH-like ion channel with four states (corresponding to ‘mh’ kinetics instead of the 9-state sodium channel with ‘m^3^h’kinetics handled in this work) is represented Figure 2.

**Figure 2.**
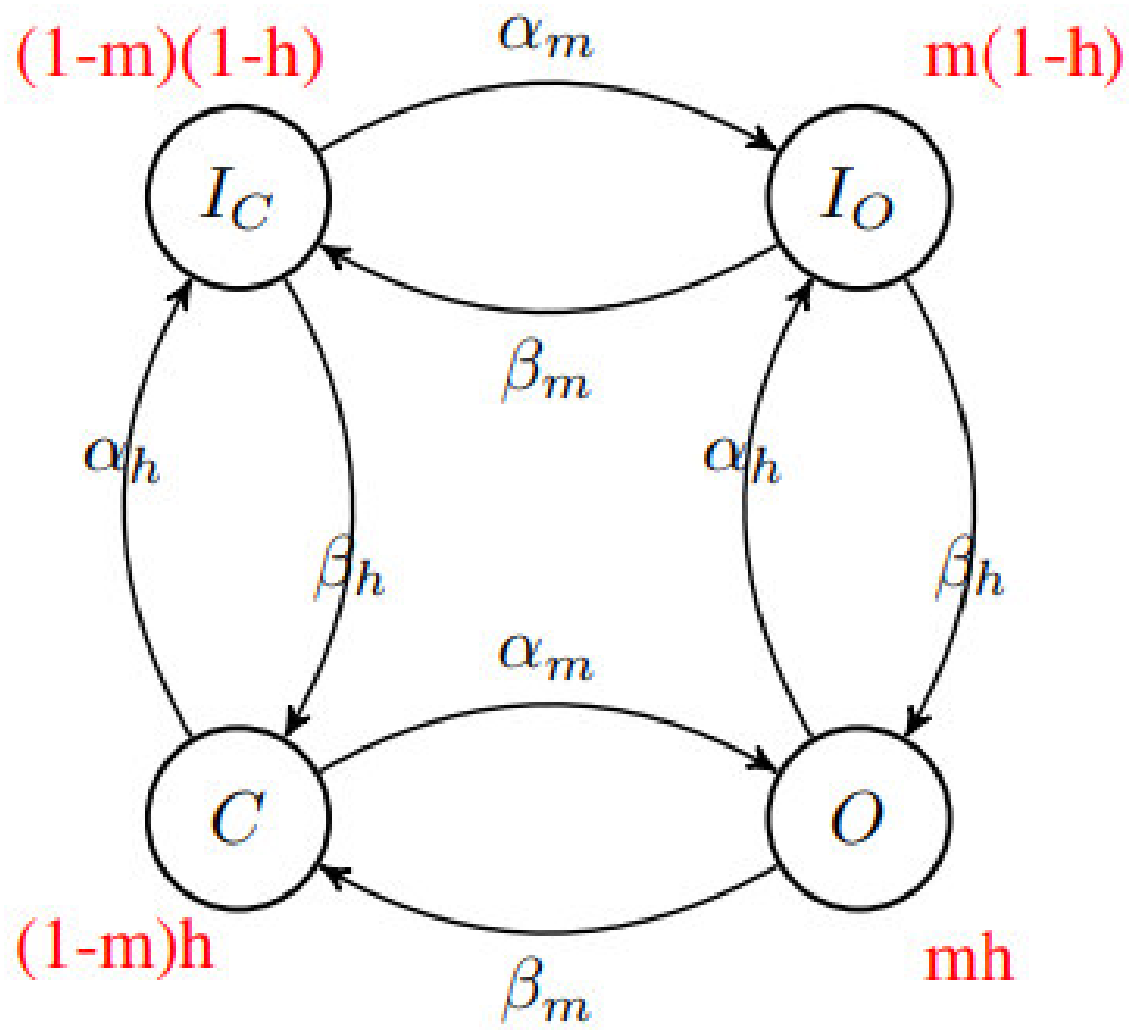
Principles of conveyance of a deterministic Hodgkin-Huxley (HH) model into a corresponding Markov model. In red, the occupancy probability for the Markov states is represented. For the open state O, the occupancy probability for the Markov state corresponds to the open probability of an equivalent Hodgkin-Huxley (HH) model. Here, for the sake of simplicity, a four-state model with one open O, one close C, and two inactivated IO and IC states is represented. Since the transition rates α_m_ and β_m_ are the same in the horizontal transitions, they can be represented with a single HH gating variable m. The same applies to αh and β_h_. In this model, the activation is independent of the activation, so the model is fully equivalent to the HH model with two gating variables m and h (modified from Barros et al, 2024).

### 2.3 Cooperative coupling via effective voltage

Cooperative interactions between neighboring channels are implemented phenomenologically. The opening of a channel is conceived to alter the local membrane potential sensed by its neighbors (mainly as consequence of the accumulation of positive charges in te inner side of the membrane. For the *i*-th channel, the effective voltage is

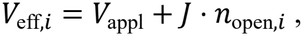

where *V*_appl_is the applied command voltage, *J*is the coupling strength in mV, and *n*_open,*i*_is the number of neighboring channels in the open state *O*. Positive cooperativity corresponds to *J* > 0(depolarizing shift in neighbors); negative cooperativity corresponds to *J* < 0(hyperpolarizing shift). All transition propensities for channel *i* are evaluated at *V*_eff,*i*_ rather than at *V*_appl_.

The neighbor count depends on the chosen topology. For the linear chain used in this study,

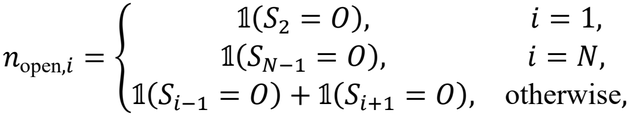

where 𝟙 is the indicator function and *S*_*j*_ is the state of channel *j*. Other topologies can be implemented by redefining *n*_open,*i*_ without changing the rest of the model.

### 2.4 Gillespie stochastic simulation algorithm

Because the number of channels is finite and gating is stochastic, the system is evolved using the exact Gillespie stochastic simulation algorithm (SSA)-a method based in the theory of stochastic jump processes, widely used in computational systems biology, particularly when the numbers of molecules are small, and stochastic fluctuations are important.) [ Gillespie, 1976, 1977]:

Formally, for a system whose state at time t is defined by vector **x**, each possible event of reaction j has a propensity function a_j_(**x**), in this study, propensities are defined in Table 1. Assuming that the process is Markovian, the waiting time τ until next event is exponentially distributed with rate equal to the sum of all individual propensities *a*_0_ = Σ_*r*_ *a*_*r*_. The simulation requires two random choices: the time to the next transition, and which event occurs. Two auxiliary random variables u_1_ and u_2_ being independent uniform random numbers on [0,1] used for stochastic sampling. The waiting time can be generated as 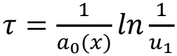.

In our implementation, we followed these steps:

1. **Calculate propensities**. For all possible reactions across all channels, compute the propensity *a*_*r*_using the current states and *V*_eff,*i*_.
2. **Total propensity**. Compute *a*_0_ = Σ_*r*_ *a*_*r*_.
3. **Time to next reaction**. Draw u_1_ ∼ *U*[0, 1]and compute *τ* = −ln(u_1_)/*a*_0_. Advance time: *t* → *t* + *τ*, with u_1_ and u_2_ being **independent uniform random numbers on [0**,**1]** used for stochastic sampling.
4. **Select reaction**. Draw u_2_ ∼ *U*[0, 1]. Find the smallest *r* such that 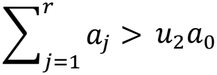.
5. **Update state**. Execute reaction *r*, changing the state of the corresponding channel.
6. **Recalculate coupling**. Update *n*_open,*i*_and *V*_eff,*i*_for the affected channel and its neighbors.
7. **Repeat** until the simulation time reaches the specified duration.

### 2.5 Simulation parameters

The simulations reported in this study use the following parameters:

| Parameter | Value |
|---|---|
| Number of channels, *N* | 12, 50, 120, 480, 691 |
| Coupling strength, *J* | 0, 1, 2, 3, 4mV |
| Topology | Linear chain |
| Holding potential | −100 mV |
| Test step | 0 mV at *t* = 10ms |
| Total duration, *T* | 50 ms |
| Time step, *dt* | 0.01 ms |
| Initial condition | All channels in *C*<sub>0</sub> |
| Temperature | 6.3 °C (HH rate constants) |

### 2.6 Thermodynamic interpretation

To quantify the magnitude of the cooperative bias in thermodynamically meaningful terms, the shift in half-activation voltage (Δ*V*_1/2_) between cooperative and non-cooperative conditions is converted to an apparent free-energy change:

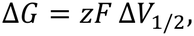

where *z* ≈ 6 (which is near to the overall effective charge for the 3m plus 1h particles of the channel) and *F*is the Faraday constant. This is compared with the thermal energy *RT* ≈ 2.58kJ/mol at 310 K to assess the magnitude of the cooperative bias relative to thermal fluctuations. Results are reported both in kJ/mol and in units of *kT*.

### 2.7 Data analysis

For each cluster size, normalized open-probability curves are computed from the simulated steady-state occupancy of the open state as a function of command voltage. *V*_1/2_is estimated directly from the normalized activation curve ad the membrane potential corresponding to 50% of activated channels. The cooperative shift Δ*V*_1/2_is defined as the difference between the *V*_1/2_obtained with *J* = 2.5mV and that obtained with *J* = 0.

## 3. Results

### 3.1 Cooperative coupling shifts the activation curve in a cluster-size-dependent manner

We first explored whether the effective-voltage coupling term produces a measurable shift in the steady-state activation curve, and whether the magnitude of that shift depends on the number of coupled channels. Simulations were run for cluster sizes ranging from *N* = 2 to *N* = 200 channels with a coupling strength of *J* = 4.0mV, and compared with the non-cooperative case (*J* = 0).

In the absence of cooperativity (*J* = 0), the half-activation voltage (*V*_1/2_) was remarkably stable across all cluster sizes, remaining between 18.0 and 19.0 mV. This confirms that the baseline independent-gating kinetics are unaffected by finite-size sampling.

When cooperative coupling was introduced (*J* = 4.0 mV), a hyperpolarizing shift in *V*_1/2_emerged. As shown in Figure 3, the magnitude of this shift is strongly dependent on cluster size. For dimers (*N* = 2), cooperativity produced a negligible shift (0.28 mV). However, as the number of coupled channels increased, the shift grew substantially: 2.0 mV at *N* = 9, 27.0 mV at *N* = 100, and 56.0 mV at *N* = 200.

**Figure 3.**
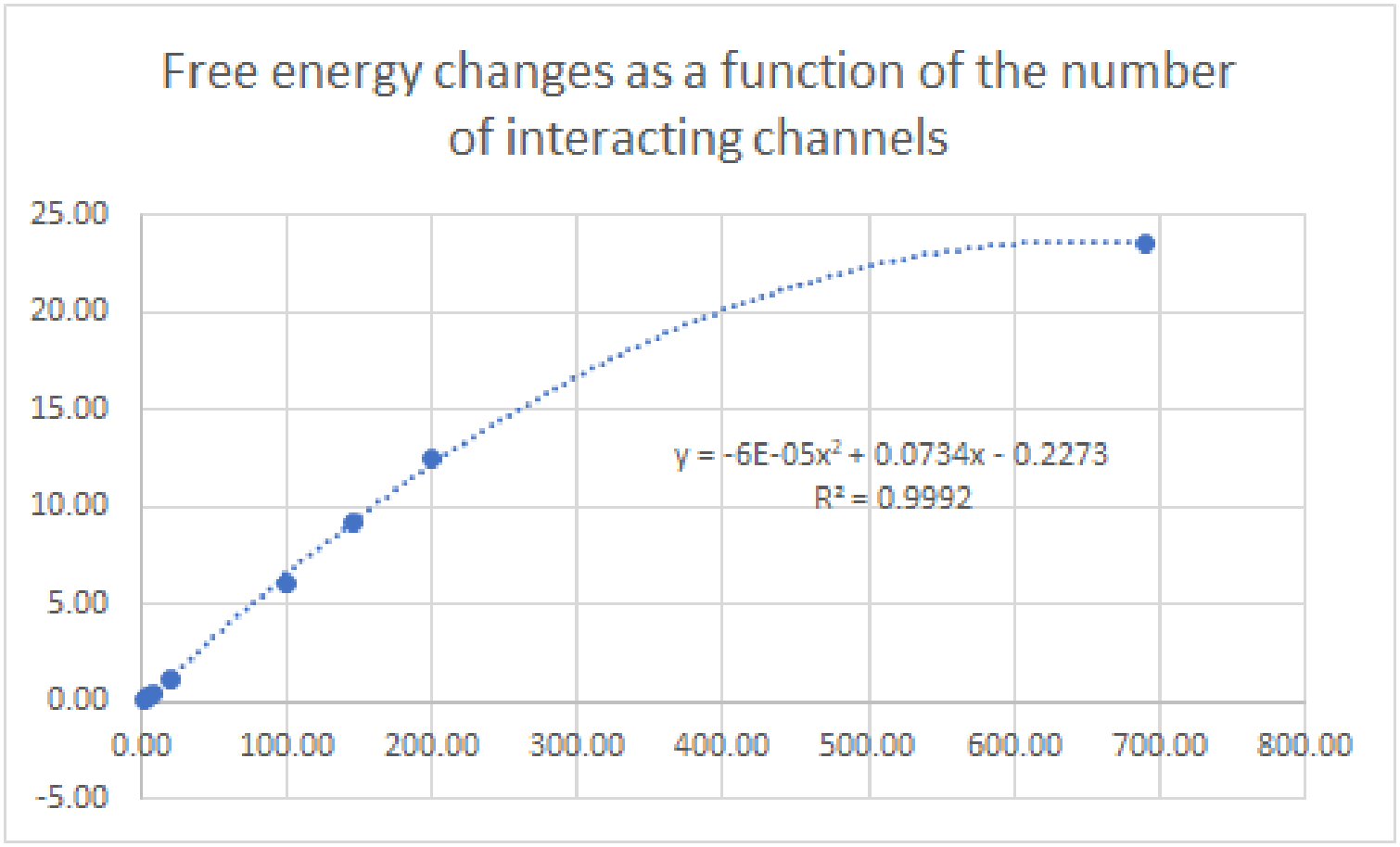
Monotonous increase in free energy changes as the number of interacting channels increases.

### 3.2 The cooperative free-energy bias crosses thermodynamic thresholds at biologically relevant cluster sizes

The apparent free-energy change Δ*G*increases monotonically with the number of coupled channels (Figure 3). The values in Table 1 span three qualitatively distinct thermodynamic regimes:

- Small clusters (*N* = 2–9): Δ*G* ≤ 0.45 *kT*. The cooperative bias is well below thermal energy and is unlikely to alter gating behavior significantly.
- Intermediate clusters (*N* = 20–100): Δ*G* ≈ 1.2–6.1 *kT*. The bias exceeds thermal energy, becoming large enough to meaningfully modulate gating statistics and action potential initiation.
- Large biological clusters (*N* ≥ 146): Δ*G* ≥ 9 *kT*. The cooperative bias becomes thermodynamically dominant, strongly favoring the open state once a critical fraction of neighbors is open.

### 3.3 Physical limits of cluster size define the valid regime of the model

At extremely large cluster sizes (*N* = 691), the linear effective-voltage formulation drives *V*_eff_ outside the physiological range. However, this regime is physically inaccessible. Plausible estimates suggest a geometric upper bound — assuming a ∼10 nm maximal channel footprint [Sato et al, 1998] and imperfect packing within a 100 nm raft — is on the order of 150–200 channels. Within this physically realistic range (*N* ≤ 200), the model remains numerically stable and produces physiologically plausible hyperpolarizing shifts. This suggests that the linear coupling model is valid for all biologically relevant cluster sizes.

## 4. Discussion

### 4.1 Principal findings

We developed a stochastic model in which cooperative interactions between sodium channels are implemented as an effective-voltage shift sensed by each channel, and we used it to quantify the thermodynamic magnitude of cooperative bias as a function of cluster size. Three findings stand out.

*First*, in the absence of cooperativity (*J* = 0), the half-activation voltage (*V*_1/2_) is remarkably stable across all cluster sizes (18.5±0.67 mV), confirming that the baseline independent-gating kinetics are robust.

*Second*, when cooperative coupling is introduced (*J* = 4 mV), it produces a hyperpolarizing shift in *V*_1/2_that dramatically scales with the number of coupled channels. The shift is negligible for dimers (0.28 mV) but grows to 27 mV at *N* = 100 and 56 mV at *N* = 200.

*Third*, converting these shifts to apparent free energy (Δ*G* = *zF*Δ*V*_1/2_) reveals three thermodynamic regimes: below thermal energy for small clusters (*N* ≤ 9, Δ*G* < 0.5 *kT*), comparable to thermal energy for intermediate clusters (*N* = 20–100, Δ*G* ≈ 1.2– 6.1 *kT*), and several-fold above thermal energy for large biological clusters (*N* = 146– 200, Δ*G* ≥ 9 *kT*). In this last regime, cooperativity is not a subtle kinetic modulation; it is a thermodynamically dominant force.

### 4.2 Physical limits define the valid regime of the model

At extremely large cluster sizes (*N* = 691), the linear effective-voltage formulation allows *V*_eff_ to exceed the physiological range of the Hodgkin-Huxley rate constants, rendering the apparent shift at *N* = 691 physically meaningless. However, this regime is biologically inaccessible. Given a background sodium channel density of ∼5,000 channels/μm^2^ and a lipid raft radius of 50–100 nm, the maximum physical capacity of a raft is roughly 200 channels, limited by steric hindrance and the physical cross-sectional area of the channel proteins. Therefore, the model’s breakdown at *N* = 691is irrelevant to physiology. Within the biologically realistic range (*N* ≤ 200), the model remains numerically stable and yields physiologically plausible hyperpolarizing shifts.

### 4.3 Relation to the three-level framework of saltatory conduction

The model is best understood as a formalization of a fourth level in the taxonomy of saltatory conduction. Level 1 (node-to-node) is anatomical and deterministic. Level 2 (cluster-to-cluster micro-saltation; Neishabouri & Faisal, 2014) is organizational and structural. Level 3 (stochastic channel-to-channel micro-saltation [Faisal & Laughlin, 2007) is stochastic and arises from the spontaneous opening of individual channels in thin axons.

Our proposal—purely electrical coupling between individual channels in high-density regions—sits at the boundary between Levels 2 and 3: it is channel-to-channel (like Level 3) but depends on the spatial proximity and density characteristic of organized clusters (like Level 2). The model confirms that this mechanism requires a sufficiently large cluster (e.g., *N* ≥ 20) to produce a thermodynamically meaningful bias, which is consistent with the observation that axonal ion channels form localized, high-density clusters at the axon initial segment.

### 4.4 Positive and negative cooperativity within a single framework

A useful property of the effective-voltage formulation is that it accommodates both positive and negative cooperativity without structural modification. Positive cooperativity corresponds to *J* > 0 (depolarizing shift in neighbors); negative cooperativity corresponds to *J* < 0 (hyperpolarizing shift).

This flexibility is relevant to the contested state of the evidence. Positive cooperativity in sodium channels has been reported repeatedly, but negative cooperativity has also been described (e.g., in early work by Neumcke and Stämpfli, 1983, and more recently in ATP-sensitive potassium channels). The model can represent both phenomena, making the sign of *J* an empirically constrained parameter rather than an assumption. This allows the same framework to address positive and negative coupling, and provides a way to ask which sign, and which magnitude, is consistent with observed activation curves.

### 4.5 Implications for pacemaking and paroxysmal depolarization shifts

Pacemaker potentials are intrinsic membrane properties that appear across cardiac, neuronal, and gastrointestinal systems [Altrup et al., 2006]. Cooperative gating between single HCN pacemaker channels has been directly observed [Dekker & Yellen, 2006], and a 2022 review explicitly lists control of cardiac pacemaking among the physiological roles of cooperative gating [Dixon et al., 2022]. Sodium channels contribute to pacemaking in a cell-type-specific manner. In globus pallidus neurons, Nav1.6-mediated resurgent currents are critical for fast spiking (Mercer et al., 2007), while in subthalamic nucleus neurons, pacemaking is driven by persistent and resurgent sodium currents (Do & Bean, 2003).

The connection to paroxysmal depolarization shifts (PDS) is more speculative but conceptually coherent. PDS are driven by sustained depolarizing currents. If cooperative gating amplifies sodium current avalanches and sharpens onset, it could lower the threshold for aberrant pacemaking and transform normal pacemaker activity into PDS-like plateau depolarizations. Cooperativity also enhances the ability of neuronal populations to phase-lock their firing to high-frequency input fluctuations [Huang et al., 2012], so exaggerated cooperativity could push populations toward hypersynchronous firing. This mechanism not necessarily should involve sodium channels alone, but also other not-synaptically driven ion channels so participate in pacemaker potential generation [Berezetskaya et al, 1996].

Conceptual support for the “aberrant pacemaking → PDS” link comes from Altrup et al. (2003), who showed that endogenous pacemaker potentials can develop into PDS under epileptogenic conditions, and from Hernández-Cáceres and Brenes (2026), who modeled this transition in the absence of synaptic inputs. Neither study addresses micro-saltatory conduction or sodium channel cooperativity, so these studies provide conceptual background rather than direct support.

### 4.6 Limitations

#### Phenomenological coupling

The effective-voltage term *J* ⋅ *n*_open,*i*_ is a phenomenological representation of cooperativity, not a structural model. It does not specify whether the physical mechanism is lipid-mediated, protein–protein, or purely electrical. Obvious effect of distance to neighboring channel is not considered. The molecular literature suggests at least two candidate mechanisms: lipid–protein interactions [Yekefallah et al., 2024] and inter-channel dimerization of voltage-sensor domains [Sumino et al., 2023]. The model is compatible with either mechanism but does not distinguish between them.

#### Topology

The simulations use a linear chain. This is a simplification; two-dimensional clusters and heterogeneous channel distributions would alter the relationship between *n*_open,*i*_ and cluster size. The linear-chain result should be read as a reference case.

#### Absence of explicit lipid-raft dynamics

The model assumes that channel proximity is given by the chosen topology and remains fixed. How lipid rafts themselves influence cooperative gating remains an open direction for further exploration.

#### The epileptogenesis link is untested

The extension from cooperativity to aberrant pacemaking and epileptogenesis is a hypothesis, not a demonstrated mechanism. No study has directly tested whether micro-saltatory coupling between individual channels creates ectopic pacemaking foci, or whether exaggerated cooperativity interacts with this mechanism to promote epileptogenesis. The experimentally observed appearance of kinks in the transformation from pacemaker potentials to PDS is suggestive, though not a demonstrated mechanism. We expect, that theoretical studies could illustrate the role of coupled channels in the transition from pacemaker potentials to PDS (Hernandez-Caceres and Brenes, 2026).

### 4.7 Testable predictions

The framework generates several predictions that could be tested experimentally or in more detailed simulations:

1. Cluster-size dependence of activation shifts. Activation curves should shift more strongly in membrane patches containing larger channel clusters. This could be tested by comparing outside-out patches with different channel densities.
2. Sign reversal with coupling strength. Negative cooperativity (*J* < 0) should produce a depolarizing shift in *V*_1/2_, opposite in direction to the positive-cooperativity case.
3. AIS plasticity and ectopic initiation. If the fourth-level mechanism operates at the axon initial segment, then the Na_v1.6 upregulation observed after status epilepticus (Feng et al., 2013) should lower the threshold for ectopic initiation.
4. Phase-locking and synchrony. Neuronal populations with enhanced cooperativity should show increased spike-timing precision and a lower threshold for hypersynchronous firing.
5. Theoretical demonstration for the role of coupled channels in the transition from pacemaker potentials to PDS. We expect that this can b achieved as result of combining the approach assumed in this study, with the one assumed previously by Hernandez-Caceres and Brenes (2026).

## 5. Conclusion

The model provides a thermodynamically explicit bridge between single-channel cooperativity and membrane-level excitability. Our group has been working on the adaptation of the Hodgkin-Huxley model to make it congruent with new evidences about excitability mechanisms (30), as well as their implications in epilepsy mechanisms (31). In this study, the main quantitative result arising from the model— that cooperative bias scales with cluster size and reaches 9–12 at physically realistic raft sizes (= 146–200)—suggests that cooperativity in lipid rafts is a thermodynamically dominant force. Whether this force also contributes to aberrant pacemaking and epileptogenesis remains an open question, but it is a question that can now be posed in a quantitative framework.

## References

1. Altrup U, Häder M, Hernandez-Cáceres JL, Malcharek S, Meyer M, Galla HJ. Epileptogenic drugs in a model nervous system: electrophysiological effects and incorporation into a phospholipid layer. Brain Res. 2006;1122(1):65–77. doi:10.1016/j.brainres.2006.09.021.

2. Altrup U, et al. Endogenous pacemaker potentials develop into paroxysmal depolarization shifts (PDSs) with application of an epileptogenic drug. Brain Res. 2003;975(1-2):73–84.

3. Barros MT, Paci M, Tervonen A, Passini E, Koivumäki JT, Hyttinen JA, Lenk K. From multiscale biophysics to digital twins of tissues and organs: future opportunities for in-silico pharmacology. IEEE Transactions on Molecular, Biological, and Multi-Scale Communications. 2024 Aug 12;10(4):576–94

4. Berezetskaya NM, Kharkyanen VN, Kononenko NI. Mathematical model of pacemaker activity in bursting neurons of snail, Helix pomatia. J Theor Biol. 1996;183(2):207–218.

5. Choi KH. Cooperative gating between ion channels. Gen Physiol Biophys. 2014;33(1):1–12. doi:10.4149/gpb_2013076

6. Dixon RE, Navedo MF, Binder MD, Santana LF. Mechanisms and physiological implications of cooperative gating of clustered ion channels. Physiol Rev. 2022;102(3):1159–1210. doi:10.1152/physrev.00022.2021.

7. Do MT, Bean BP. Subthreshold sodium currents and pacemaking of subthalamic neurons: modulation by slow inactivation. Neuron. 2003 Jul 3;39(1):109–20. doi: 10.1016/S0896-6273(03)00360-X. PMID: 12848936.

8. Faisal AA, White JA, Laughlin SB. Stochastic simulations on the reliability of action potential propagation in thin axons. PLoS Comput Biol. 2007;3(5):e79. doi:10.1371/journal.pcbi.0030079

9. Feng, L., Li, A. P., Wang, M. P., Sun, D. N., Wang, Y. L., Long, L. L., & Xiao, B.(2013). Plasticity at axon initial segment of hippocampal CA3 neurons in rat after status epilepticus induced by lithium–pilocarpine. Acta Neurochirurgica, 155(12), 2373–2380.

10. Gillespie DT. A general method for numerically simulating the stochastic time evolution of coupled chemical reactions. Journal of Computational Physics. 1976,Vol. 22, No. 4, pp. 403–434;

11. Gillespie DT. Exact stochastic simulation of coupled chemical reactions. The Journal of Physical Chemistry. 1977, Vol. 81, No. 25, pp. 2340–2361; DOI: 10.1021/j100540a008

12. Dekker JP, Yellen G. Cooperative gating between single HCN pacemaker channels. J Gen Physiol. 2006;128(5):561–567. doi:10.1085/jgp.200609599.

13. Hernández-Cáceres JL, Brenes, O. (2026). The membrane origin of epileptic-related paroxysms: numerical experiments to model the transition from a pacemaker potential to paroxysmal depolarization shifts in the absence of synaptic inputs. Biophysical Reviews

14. Kiss T, Nagy K (1985). Interaction between sodium channels in mouse neuroblastoma cells. European Biophysics Journal, 12(1), 13–18.

15. Hodgkin AL, Huxley AF. A quantitative description of membrane current and its application to conduction and excitation in nerve. J Physiol. 1952;117(4):500–544. doi:10.1113/jphysiol.1952.sp004764.

16. Huang M, Volgushev M, Wolf F. A small fraction of strongly cooperative sodium channels boosts neuronal encoding of high frequencies. PLoS One. 2012;7(5):e37629. doi:10.1371/journal.pone.0037629.

17. Ilin V, Malyshev A, Wolf F, Volgushev M. Fast computations in cortical ensembles require rapid initiation of action potentials. J Neurosci. 2013 Feb 6;33(6):2281–92. doi: 10.1523/JNEUROSCI.0771-12.2013. PMID: 23392659; PMCID: PMC3964617.

18. Kumar J, Gupta PD, Ghosh S. Investigating the role of axonal ion channel cooperativity in action potential dynamics: Studies on Hodgkin-Huxley’s model. Biophys Chem. 2024;311:107257.

19. Khodorov BI. The Problem of Excitability: Electrical Excitability and Ionic Permeability of the Nerve Membrane. New York: Plenum Press; 1974. 330 p.

20. Mercer JN, Chan CS, Tkatch T, Held J, Surmeier DJ. Nav1.6 sodium channels are critical to pacemaking and fast spiking in globus pallidus neurons. J Neurosci. 2007 Dec 5;27(49):13552–66. doi: 10.1523/JNEUROSCI.3430-07.2007. PMID:18057213; PMCID: PMC6673100.

21. Neishabouri A, Faisal AA. Saltatory conduction in unmyelinated axons: clustering of Na(+) channels on lipid rafts enables micro-saltatory conduction in C-fibers. Front Neuroanat. 2014;8:109. doi:10.3389/fnana.2014.00109;

22. Neumcke, B., & Stämpfli, R. (1983). Alteration of the conductance of Na channels in the nodal membrane of frog nerve by holding potential and tetrodotoxin. Biochimica et Biophysica Acta (BBA) -Biomembranes, 727(1), 177–184.

23. Nikitin ES, Bal NV, Malyshev A, Ierusalimsky VN, Spivak Y, Balaban PM, et al. Encoding of high frequencies improves with maturation of action potential generation in cultured neocortical neurons. Front Cell Neurosci. 2017;11:28. doi:10.3389/fncel.2017.00028

24. Nikitin ES, Malyshev AY, Balaban PM, Volgushev MA. Physiological Aspects of the Application of Hodgkin-Huxley Model of Action Potential Initiation for Invertebrate and Vertebrate Neurons. Zh Vyssh Nerv Deiat Im I P Pavlova. 2016;66(3):279–288.

25. Sato, C., Sato, M., Iwasaki, A., Doi, T., & Engel, A. (1998). The sodium channel has four domains surrounding a central pore. Journal of Structural Biology, 121(3), 314–325. 10.1006/jsbi.1998.3990

26. Selimi Z, Rougier JS, Abriel H, Kucera JP. A detailed analysis of single-channel Nav1.5 recordings does not reveal any cooperative gating. J Physiol. 2023;601(17):3847–3868. doi:10.1113/JP284861;

27. Sumino A, Sumikama T, Shibata M, Irie K. Voltage sensors of a Na channel dissociate from the pore domain and form inter-channel dimers in the resting state. Nat Commun. 2023;14(1):8112. doi:10.1038/s41467-023-43347-3

28. Tarasov M, Ammon M, Wirth JO, Hampton C, Selimi Z, Veeraraghavan R, Radwański PB. Nanoscale organization in the cell membrane dynamically modulates the biophysics of voltage-gated sodium channels. Nature Communications| (2026) 17:6218 10.1038/s41467-026-72387-8

29. Yekefallah M, van Aalst EJ, van Beekveld RAM, Eason IR, Breukink E, Weingarth M, et al. Cooperative gating of a K channel by unmodified biological anionic lipids viewed by solid-state NMR spectroscopy. J Am Chem Soc. 2024;146(7):4421–4432. doi:10.1021/jacs.3c09266

30. Hernandez-Caceres JL., Dzhimak SS., Semenov DA, Drobotenko MI., Nechipurenko Y D. Models of nerve impulse generation and conduction. Biophysics (2022), 67(4), 582–592.

31. Nechipurenko YD, Reyes RG, Hernandez-Caceres JL. Hypothesis on pollution of neuronal membranes, epilepsy and ketogenic diet. Biophysics (2021), 66(6), 956–964.

